# Convergent transcriptomic programs underlying MUC5B protein abundance and lung abnormalities

**DOI:** 10.64898/2026.12.02.770903

**Authors:** Yingping Wang, Corinne Hennessy, Kristina Hatakka, Stephen M. Humphries, Evgenia Dobrinskikh, Dana A. Godfrey, Jonathan Cardwell, Anna Peljto, Cheryl L. Ackert-Bicknell, Samir N. P. Kelada, Gregory R. Keele, David E. Clouthier, Ivana V. Yang, David A. Schwartz

## Abstract

The *MUC5B* promoter variant rs35705950 is the strongest known risk factor for idiopathic pulmonary fibrosis (IPF), yet its incomplete penetrance suggests that additional factors influence fibrotic outcomes. We investigated the genetic and epithelial transcriptional programs underlying variation in MUC5B protein abundance and the extent of radiographic interstitial lung abnormalities in 480 Diversity Outbred (DO) mice 10 weeks after bleomycin-induced lung injury. All founder strains of DO mice are homozygous for the orthologous *Muc5b* risk variant. Epithelial gene expression in mouse lungs was extensively influenced by cis- and trans-eQTLs, including a chromosome 17 trans-eQTL associated with a cilia-related transcriptional program. Gene expression changes associated with MUC5B protein abundance and radiographic lung abnormalities were highly concordant in both magnitude and direction. Genes associated with both MUC5B protein abundance and radiographic lung abnormalities showed stronger functional enrichment than genes preferentially associated with either phenotype. A co-expression gene module associated with both MUC5B protein abundance and radiographic lung abnormalities connected a *Muc5b* characterized secretory/club-like epithelial program with a basal epithelial program characterized by *Trp63, Krt5, Krt14*, and *Krt17*. These findings indicate that genetically regulated epithelial transcriptomic responses contribute to differences in MUC5B abundance and lung abnormalities and may help explain variable fibrotic outcomes among individuals with the same MUC5B promoter genotype.

## Introduction

Idiopathic pulmonary fibrosis (IPF) is a chronic, progressive fibrotic lung disease characterized by the replacement of healthy tissue with remodeled lung that is incapable of gas exchange, ultimately leading to respiratory failure and decreased survival (1-4). *MUC5B* promoter variant rs35705950 is the dominant risk factor for IPF. The risk allele is present in >50% of affected patients, and accounts for at least 50% of the genetic risk of this disease (5). However, the *MUC5B* risk variant has a low penetrance. Approximately 19% of the general population carry one or two copies of the risk allele (5), yet the global prevalence of IPF is approximately 17.7 per 100,000 individuals (6-8).

The Diversity Outbred (DO) mouse population was derived from eight genetically diverse founder strains: 129S1/SvImJ, NZO/H1LtJ, A/J, PWK/PhJ, WSB/EiJ, NOD/ShiLtJ, CAST/EiJ, and C57BL/6J. All eight strains carry the same genotype at the orthologous site corresponding to the human *MUC5B* promoter risk variant. Despite this shared genotype, these strains exhibited marked differences in MUC5B protein abundance and the extent of bleomycin-induced lung injury. Moreover, the relationship between MUC5B protein and the extent of lung injury varied among strains (9). Subsequent analysis of Diversity Outbred (DO) mice derived from these eight founder strains further revealed that the MUC5B protein abundance is regulated by the Muc5b locus in an early stage (3-week) after bleomycin induced lung injury, a time point typically associated with peak fibrosis in C57BL/6J mice, whereas multiple genetic modifiers independent of Muc5b collectively regulate radiographic interstitial lung abnormalities outcome at 10-week, a time point generally associated with fibrosis resolution in C57BL/6J mice, although the fibrosis and resolution progression vary across genetically diverse strains (10).

However, it remains unclear which gene expression changes contribute to biological pathways involved in the late stages of lung injury and whether these transcriptional changes are regulated by genetic loci. Using lung epithelial transcriptomic data, MUC5B protein abundance, and radiographic interstitial lung abnormality score (radiomic ILD score) from genetically diverse mice 10 weeks after bleomycin-induced lung injury, we investigated gene expression patterns associated with MUC5B protein abundance and radiomic ILD score, their shared and distinct biological pathways, and the genetic regulatory landscape of gene expression in the mouse lung epithelium.

## Results

### MUC5B protein abundance and radiomic ILD score are associated with concordant gene expression changes and shared biological pathways

MUC5B protein abundance was significantly correlated with radiomic ILD score (r = 0.25, p = 2.6 × 10^−8^). However, phenotypic clustering based on MUC5B protein abundance and radiomic ILD score revealed a small subset of mice with discordant MUC5B abundance-radiomic ILD score patterns. For example, Clusters 7 and 12 exhibited similarly low MUC5B protein abundance but significantly different radiomic ILD score (Fig. 1A), suggesting that genetically diverse mice can develop varying degrees of radiographic lung abnormalities in the context of comparable MUC5B protein abundance.

**Figure 1.**
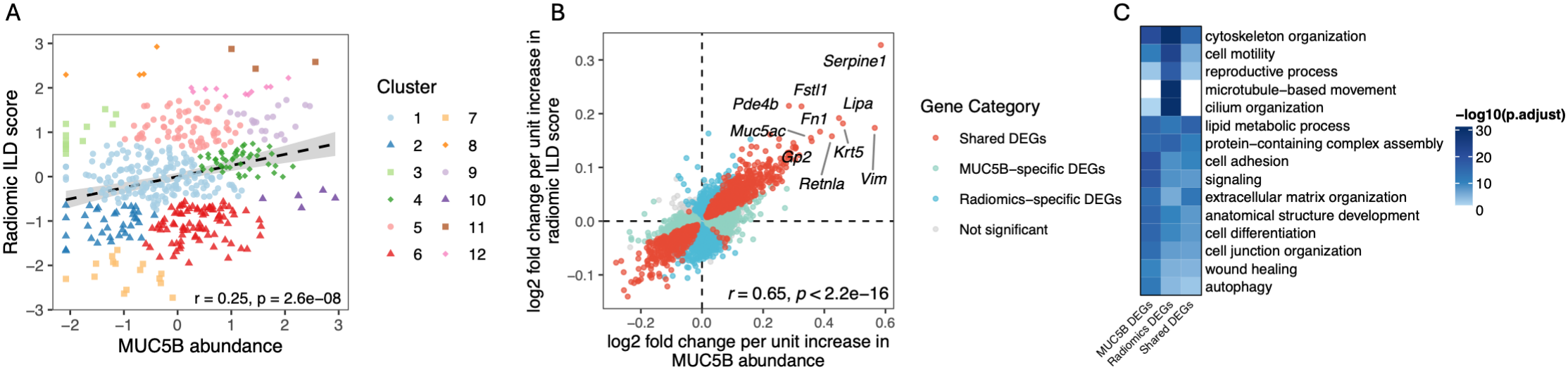
Transcriptional programs associated with MUC5B protein abundance and radiomic ILD score. (A) Distribution of MUC5B protein abundance and radiomic ILD score across mice clusters. Colors and shapes indicate the assigned clusters (1-12). The Pearson correlation coefficient (r) between MUC5B and radiomic ILD score and the corresponding p value are shown. The dashed line represents the overall linear regression fit, with the shaded area indicating the 95% confidence interval. (B) Comparison of MUC5B protein abundance- and radiomic ILD score-related gene expression fold changes. Genes are classified according to whether they are significantly associated with both traits (shared), MUC5B-specific, Radiomics-specific, or Not significant. The correlation coefficient and associated p value quantify concordance of fold change between the two models. (C) Heatmap showing GO Slim Biological Process categories enriched among three gene sets: MUC5B protein abundance-related differentially expressed genes (DEGs), radiomic ILD score related DEGs, DEGs shared between MUC5B protein abundance and radiomic ILD score. Heatmap colors represent the −log10 transformed minimum Benjamini-Hochberg-adjusted p value among significantly enriched GO terms mapped to each GO Slim category, with darker blue indicating stronger enrichment evidence. White indicates no mapped GO term meeting the significance threshold (adjusted p < 0.05).

Using RNA-seq data from EpCAM^+^ cells, we identified 2,873 genes whose expression varied significantly with MUC5B protein abundance and 3,461 genes whose expression varied significantly with the radiomic ILD score. Among these genes, 1,396 genes showed same expression change directions for MUC5B protein abundance and radiomic ILD score, and the estimated fold changes in gene expression for MUC5B protein abundance and radiomic ILD score were strongly positively correlated (r = 0.65, p < 2.2 × 10^−16^; Fig. 1B).

Functional enrichment analysis of DEG sets revealed shared biological pathways for MUC5B protein abundance and radiomic ILD score (Fig. 1C). MUC5B-related DEGs, radiomic ILD score-related DEGs, and DEGs shared between the two phenotypes showed broadly similar enrichment patterns, particularly in cytoskeleton organization, protein-containing complex assembly, lipid metabolic processes, cell adhesion, and extracellular matrix organization. Notably, radiomic ILD score-related DEGs showed significant enrichment in cilium organization and microtubule-based movement.

Overall, these findings indicate that MUC5B protein abundance and radiomic ILD score are correlated, and share transcriptional expression changes and biological pathways.

### The Chr17 trans-eQTL hotspot regulates a cilia-related transcriptional program

Genome-wide eQTL mapping identified 7,029 cis-eGenes (genes with at least one significant cis-eQTL) and 1,301 trans-eGenes, indicating extensive local genetic regulation of gene expression in mouse lung epithelial cells. Most trans-regulated eGenes (1,229; 94.5%) were associated with a single trans-eQTL.

The genomic distribution of trans-eQTLs revealed a prominent hotspot on chromosome 17 range 88.8-89.8 Mb, encompassing trans-eQTL for 80 genes (Fig. 2A). Conditional mapping using the peak SNP from the strongest trans-eQTL association among the 80 genes as a covariate substantially attenuated the trans-eQTL signals across these genes (Supplementary Fig. 1), demonstrating that these associations largely reflect a shared genetic signal at the chromosome 17 hotspot. We therefore analyzed these 80 genes as a coordinated trans-regulated gene set.

**Figure 2.**
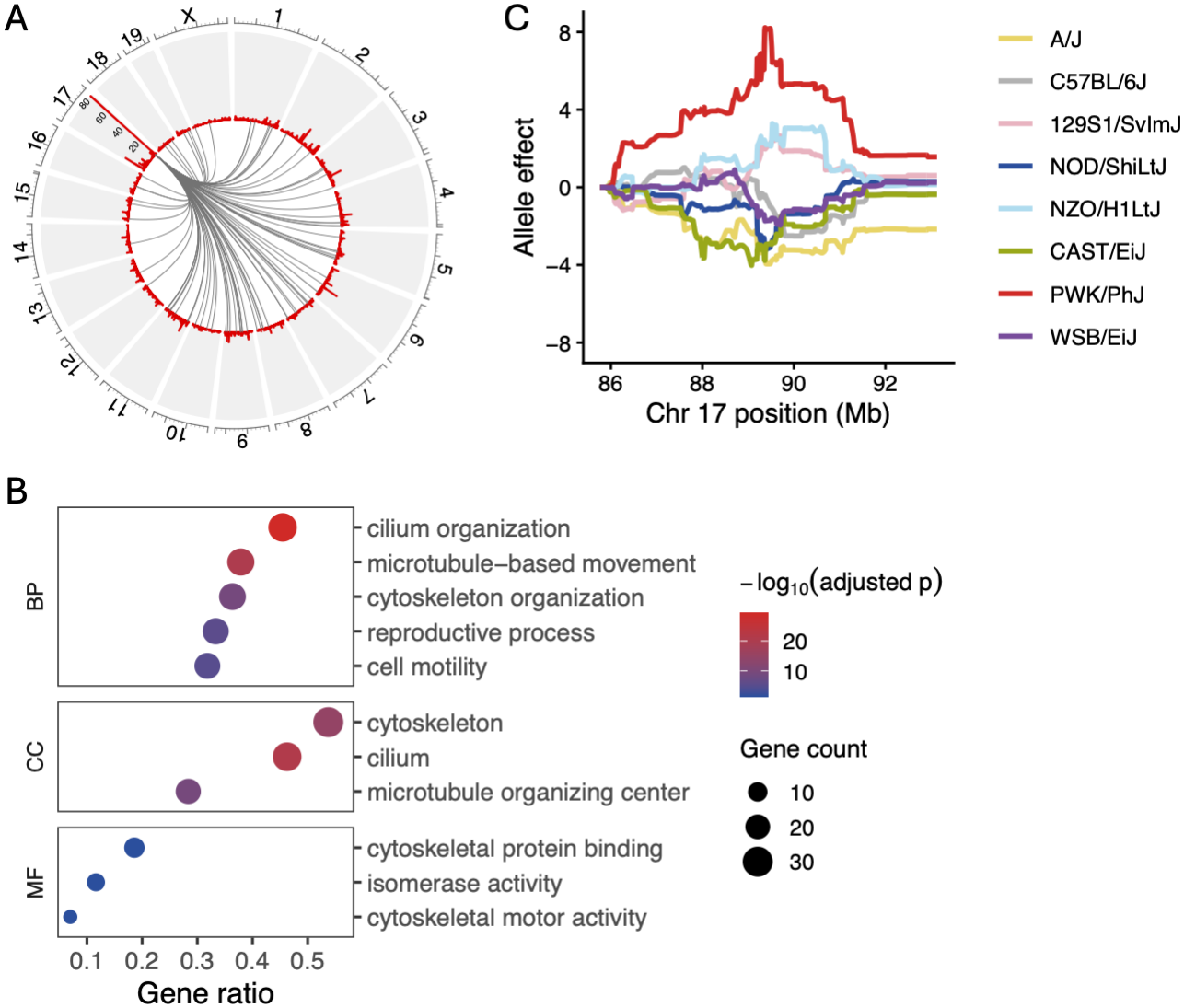
trans-eQTL hotspot on Chromosome 17 (Chr 17). (A) Circos plot showing the trans-eQTLs density and target genes of Chr17 hotspot. The outer ring represents trans-eQTL density, quantified as the number of trans-eQTLs per 1-Mb genomic window, highlighting a prominent hotspot on Chr17. The curved lines within the circle connect trans-eQTL loci within the Chr17 hotspot to their corresponding target genes. (B) Gene set enrichment analysis of the 80 genes regulated by the chromosome 17 trans-eQTL hotspot, showing enrichment of cilium-, microtubule- and cytoskeleton-related biological processes. (C) Founder allele effects across the Chr17 QTL interval for the first principal component (PC1) of expression across the 80 genes, showing the strongest positive effect for the PWK/PhJ allele.

Functional enrichment of the 80 target genes showed strong enrichment for cilium-, microtubule- and cytoskeleton-related processes (Fig. 2B), indicating that the chromosome 17 hotspot regulates a coordinated transcriptional program related to ciliary structure and function.

We mapped the first principal component (PC1) of the 80 target genes expression profiles and identified an eQTL peak on chromosome 17 at 89.37 Mb. SNP-level association analysis showed that the strongest associated variants shared the PWK/PhJ founder haplotype. Consistent with this pattern, founder-allele effect estimates across the QTL interval showed the largest effect for the PWK/PhJ allele (Fig. 2C). The trans-eQTL interval contains one protein-coding gene, *Fshr*, which is primarily associated with reproductive function and was not detected in our lung epithelial RNA-seq data, and two long noncoding RNAs (lncRNAs), *4933400B14Rik* and *Gm4719*, for which expression data were unavailable. Although one or both lncRNAs may mediate the trans-regulatory effects observed at this locus, the available expression data did not allow us to identify the causal regulatory intermediate underlying the trans-eQTL hotspot and further experimental studies are needed.

**Supplementary figure 1.**
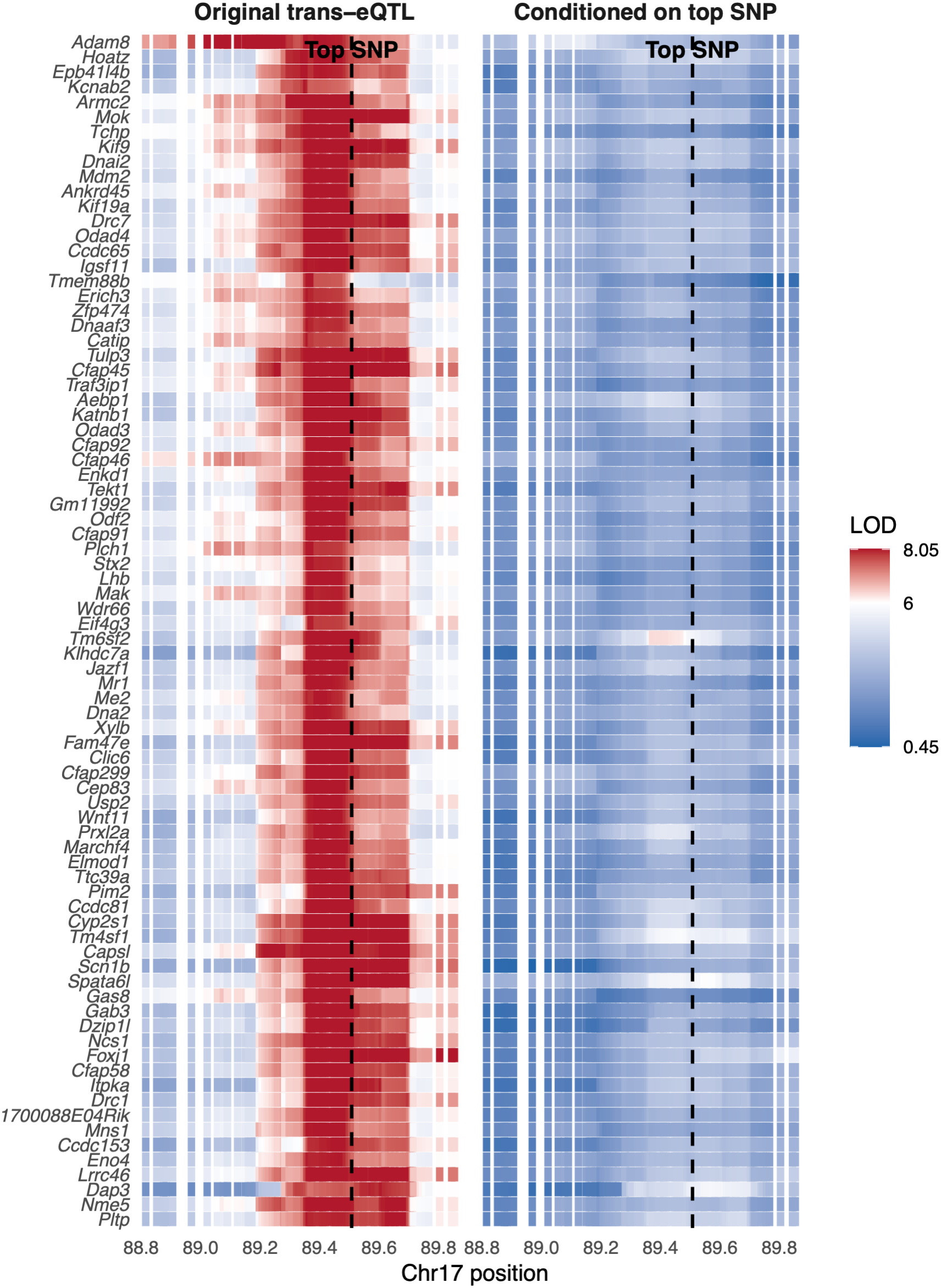
The chromosome 17 (Chr17) hotspot is largely driven by a shared genetic regulatory signal. Heatmaps show LOD scores for 80 genes with trans-eQTLs mapping to the Chr17 hotspot before (left) and after (right) conditioning on the top SNP at Chr17 89.5074 Mb. Genes are shown on the y-axis and genomic position on the x-axis. The dashed vertical line indicates the position of the top SNP. Both panels use the same color scale; LOD scores ≤6 range from blue to white, scores between 6 and the genome-wide significance threshold (LOD = 8.05, adjusted p = 0.05) range from white to red, and scores ≥8.05 are shown in dark red. Conditioning on the top SNP substantially attenuated the trans-eQTL signals across the 80 genes.

### Genes associated with both MUC5B protein abundance and radiomic ILD score show greater functional coherence

Among genes with significant eQTLs and significant expression changes for both MUC5B protein abundance and the radiomic ILD score, separate partial least squares (PLS) analyses identified 290 genes expression contributed to explaining variation in both MUC5B protein abundance and the radiomic ILD score (dual-associated genes), along with 188 MUC5B-specific (MUC5B-associated) and 189 radiomic ILD score-specific (radiomics-associated) genes (Fig. 3A). Among the genes associated with both MUC5B protein abundance and radiomic ILD score, *Fstl1, Ptgs2, Dpyd*, and *Serpine1* showed some of the strongest joint variable importance in projection (joint-VIP) signals for MUC5B abundance and the radiomic ILD score.

**Figure 3.**
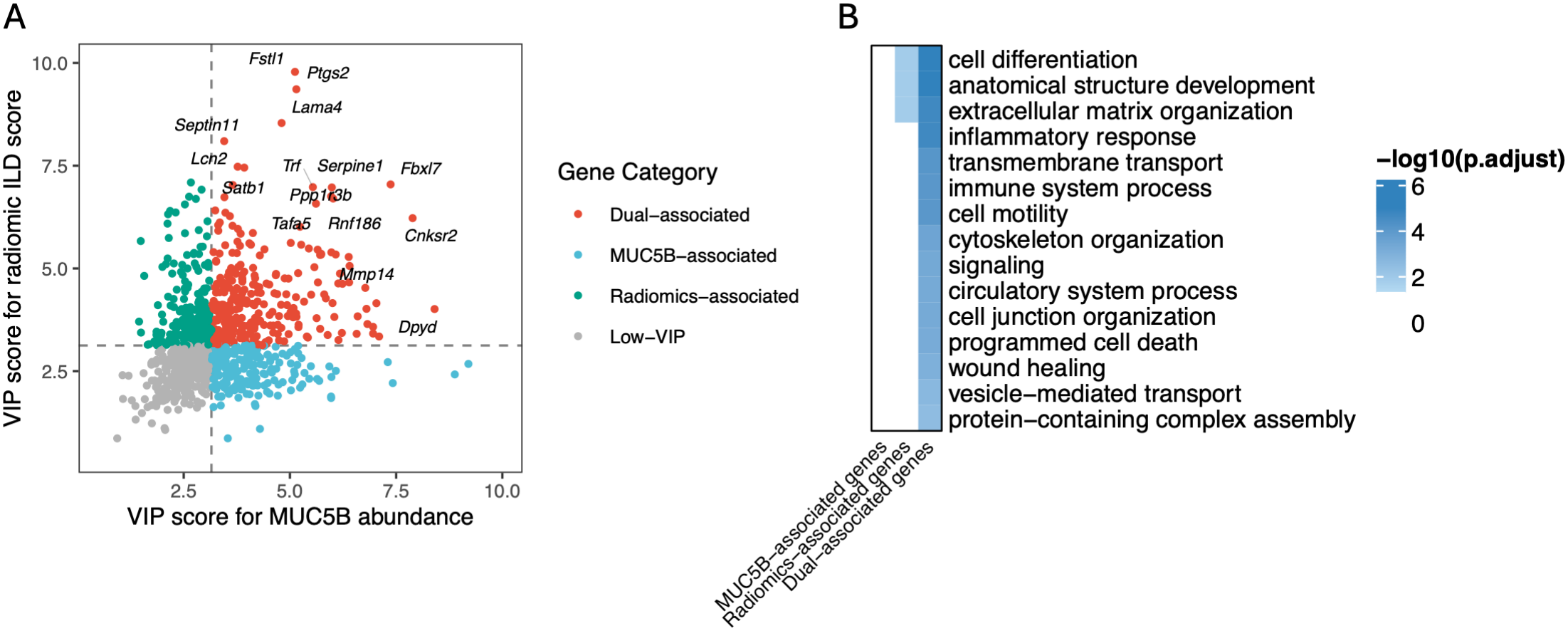
Genes associated with MUC5B protein abundance and radiomic interstitial lung abnormality score (radiomic ILD score) associated genes and their functional pathway enrichment. (A) Scatterplot showing variable importance in projection (VIP) scores derived from separate partial least squares (PLS) analyses of MUC5B protein abundance (x-axis) and radiomic ILD score (y-axis). Genes were classified as contributing to variation in both MUC5B abundance and radiomic ILD score (Dual-associated, red), MUC5B abundance only (MUC5B-associated, blue), or radiomic ILD score only (Radiomics-associated, green). Gray points represent genes below the VIP thresholds for both phenotypes. Dashed lines indicate the median VIP scores used as thresholds for gene classification. Selected genes with high VIP scores for both MUC5B abundance and radiomic ILD score, including *Fstl1, Ptgs2, Dpyd*, and *Serpine1*, are labeled. (B) Heatmap showing functional enrichment of genes associated with MUC5B abundance only (MUC5B-associated), radiomic ILD score only (Radiomics-associated), or both phenotypes (Dual-associated). Dual-associated genes exhibited stronger enrichment across multiple biological processes compared with phenotype-specific genes.

Dual-associated genes showed substantially stronger functional enrichment, including cell differentiation, anatomical structure development, extracellular matrix organization, inflammatory response, transmembrane transport and immune system process (Fig. 3B). In contrast, despite the comparable numbers of genes in the three gene sets, MUC5B-specific or ILD-specific genes showed few, if any, enriched pathways. This finding indicates that dual-associated genes converge more strongly on coherent biological pathways than the genes only specifically associated with MUC5B protein abundance or radiomic ILD score.

### A co-expression gene module associated with MUC5B protein abundance and radiomic ILD score reflects airway epithelial remodeling

To identify coordinated gene expression programs associated with MUC5B protein abundance and radiomic ILD score, we performed weighted gene co-expression network analysis (WGCNA) and identified multiple co-expression modules. The cyan module showed the strongest association with MUC5B protein abundance (r = 0.38, p = 2.2 × 10^−16^) and was also the only module significantly associated with radiomic ILD score (r = 0.27, p = 5.6 × 10^−8^) (Fig. 4A).

**Figure 4:**
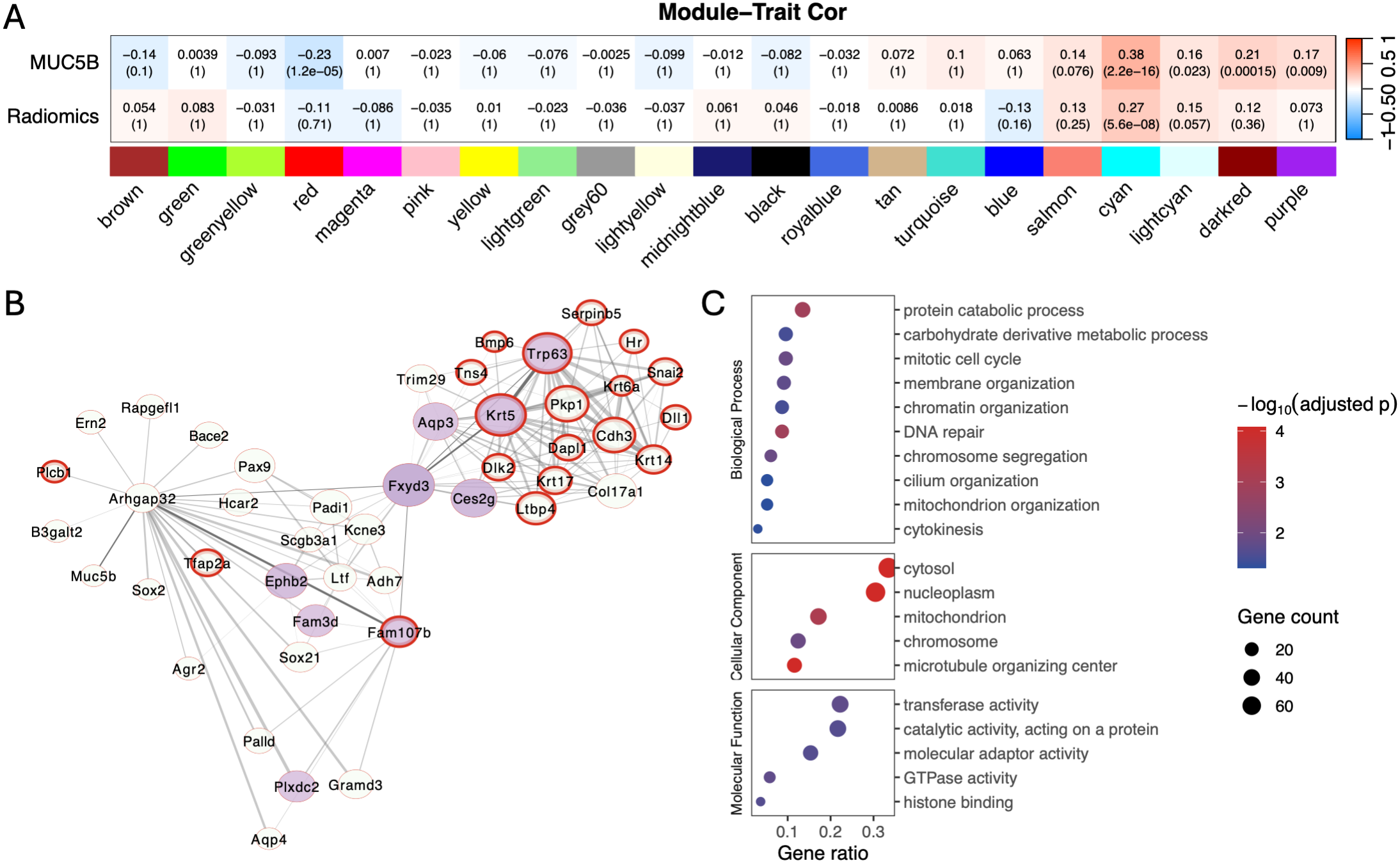
Co-expression gene module associated with MUC5B protein abundance and radiomic ILD score. (A) Module-trait correlations between WGCNA module eigengenes and MUC5B protein abundance or radiomic ILD score. Values indicate Pearson correlation coefficients, with corresponding p values shown in parentheses. (B) Co-expression network of genes in the cyan module. Node size represents intramodular connectivity, pink fill indicates genes with module membership (MM) > 0.8, and red borders indicate genes with gene significance (GS) > 0.2 for both MUC5B and radiomic ILD score. Edge width represents connection strength based on topological overlap (TOM); only connections with TOM weight > 0.1 are shown. (C) Gene Ontology (GO) Slim Biological Process enrichment of genes in the cyan module.

Visualization of the cyan module co-expression network revealed two interconnected epithelial genes featured gene subnetworks (Fig. 4B). One subnetwork contained genes that are highly expressed in pathological club cells including *Muc5b* and *Scgb3a1*, whereas the other was characterized by a basal epithelial program marked by *Trp63* and multiple keratins, including *Krt5, Krt6a, Krt14*, and *Krt17. Fxyd3* connected the two subnetworks and has previously been identified as a marker of an intermediate epithelial state along the club-to-basal cell transition in a mouse model of telomere dysfunction (11).

Functional enrichment of the cyan module highlighted protein catabolic processes, DNA repair, and cytoskeleton-related cellular components, including the microtubule organizing center (Fig. 4C).

### Cross-species evidence and functional relevance of candidate genes

Among the 70 genes in the top 50% of joint-VIP scores, 20 showed significant eQTLs, disease-interactive eQTLs, or differential expression in at least one lung epithelial cell type in previously published datasets (12) (Fig. 5). None of the eQTL intervals for these genes overlapped the previously identified QTL intervals for either MUC5B protein levels or radiomics-derived fibrosis features in the Diversity Outbred cohort (10).

**Figure 5:**
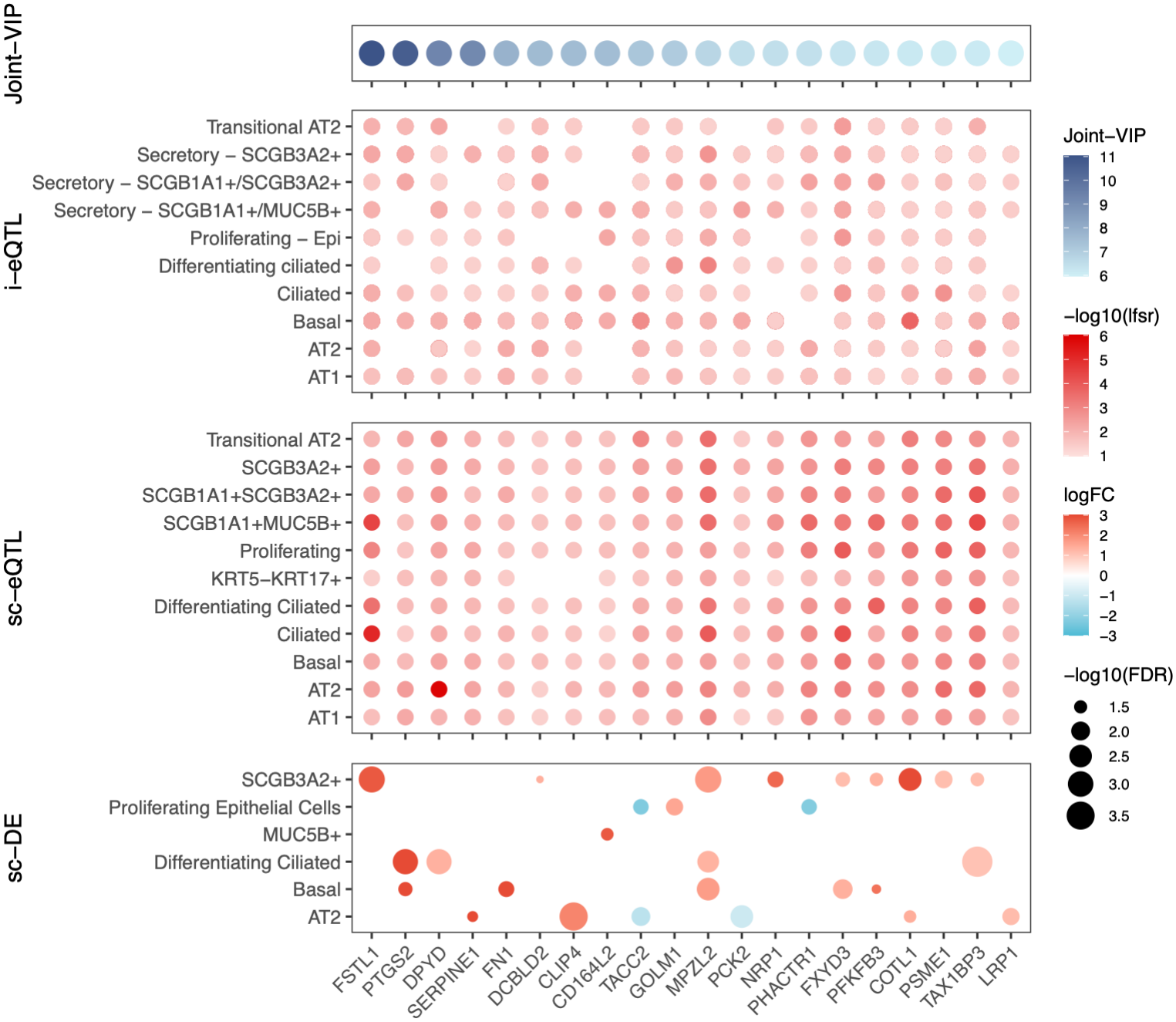
Human lung epithelial transcriptomic evidence for candidate genes identified by joint-VIP score. The dot plots show cell-type-specific disease-interactive eQTLs (ie-QTLs), single-cell eQTLs (sc-QTLs), and differential expression (sc-DE) for candidate genes in human lung epithelial cells. Genes are arranged in columns, with corresponding joint-VIP scores shown in the top panel. Dot color represents joint-VIP scores (top), −log10(local false sign rate (lfsr)) for ie-QTLs and sc-QTLs, and log fold changes (logFC) for sc-DE. Dot size in the sc-DE panel represents −log10(false discovery rate (FDR)).

We further examined whether these 20 genes were involved in the biological processes enriched among shared DEGs associated with both MUC5B protein abundance and radiomic ILD score. Several genes were annotated to these processes, including lipid metabolic process (*Ptgs2, Golm1, Pck2*, and *Lrp1*), cell adhesion (*Serpine1, Fn1, Nrp1*, and *Lrp1*), extracellular matrix organization (*Fn1* and *Lrp1*), and cytoskeleton organization (*Clip4, Nrp1, Phactr1, Cotl1*, and *Lrp*1). Notably, *Lrp1* was associated with all four processes, while *Fn1* and *Nrp1* were each associated with two.

Together, these findings provide cross-species support for the potential relevance of these candidate genes to MUC5B-associated lung abnormality, although further functional validation is needed to establish their mechanistic roles.

## Discussion

The *MUC5B* promoter variant rs35705950 is the strongest known risk factor for IPF, yet the incomplete penetrance of the *MUC5B* risk allele indicates that additional factors modify the relationship between increased MUC5B and fibrosis. In this study, we used genetic and lung epithelial transcriptomic variation in bleomycin-challenged Diversity Outbred mice to investigate the molecular basis of variation in MUC5B protein abundance and radiographic interstitial lung abnormalities in the context of same *Muc5b* promoter genotype.

A central finding of this study is that MUC5B and lung abnormalities are linked through coordinated epithelial transcriptional changes. The strong concordance in the magnitude and direction of gene expression changes associated with MUC5B protein abundance and radiographic interstitial lung abnormalities suggests that these two phenotypes share underlying molecular processes. Genes associated with both phenotypes were enriched in pathways related to epithelial differentiation, extracellular matrix organization, inflammatory response, and immune system processes, suggesting that variation in MUC5B abundance and lung injury occurs in the context of broader epithelial injury and remodeling responses rather than as an isolated change in mucin production. This interpretation is further supported by our co-expression network analysis, which identified a MUC5B-associated module that was also significantly associated with radiographic lung abnormalities. The organization of this module into interconnected secretory/club-like and basal epithelial transcriptional networks suggests that variation in MUC5B abundance and lung injury is closely associated with changes in epithelial cell programs characteristic of airway remodeling. This interpretation is consistent with previous studies describing abnormal airway epithelial remodeling in mice fibrotic lungs, where abnormal epithelial remodeling occurs in distal fibrotic regions and MUC5B is expressed in remodeled distal airways and honeycomb cysts (13).

A recent scRNA-seq study of lung epithelial cells in a mouse model of telomere dysfunction described a pathological epithelial trajectory from *Scgb1a1*-expressing club cells through a pathological *Scgb3a1*/*Muc5b*-expressing state toward a *Krt5*/*Krt17*/*Trp63* basal cell program. *Fxyd3*, which connects the secretory/club-like and basal epithelial subnetworks in our analysis, was expressed in an intermediate proliferative epithelial population along this trajectory (11). These transcriptional features closely resemble the interconnected subnetworks identified in our analysis, suggesting that the coordinated transcriptional changes associated with MUC5B and radiographic lung abnormalities in our study may reflect epithelial remodeling processes similar to those identified at single-cell resolution in other models of lung injury. Although our bulk epithelial RNA-seq data cannot establish a cell-state transition, or determine whether these transcriptional changes contribute causally to fibrosis, the convergence of our network findings with these previous observations supports a relationship between transcriptional variation associated with both MUC5B and interstitial lung abnormality and pathological airway epithelial remodeling.

The enrichment of cilium-related genes among the targets of the chromosome 17 trans-eQTL hotspot and the co-expression of secretory/club-like and basal epithelial genes associated with both MUC5B abundance and radiographic lung abnormalities raise an important question about the extent to which cellular composition within the EpCAM+ epithelial population influences these observations. These findings may reflect variation in the relative abundance of epithelial cell populations, transcriptional changes within individual cell types, or a combination of both. Distinguishing between these possibilities is challenging with the available bulk epithelial RNA-seq data. Future studies at single-cell resolution will be needed to determine the relative contributions of cellular composition and cell type-specific transcriptional regulation to the observed associations.

Among the genes that contributed strongly to both MUC5B protein abundance and radiographic interstitial lung abnormalities, *Serpine1* and *Fstl1* are particularly relevant to fibrotic lung disease. *SERPINE1* encodes plasminogen activator inhibitor-1 (PAI-1), which regulates fibrinolysis and has also been linked to epithelial senescence and pulmonary fibrosis (14). PAI-1 is increased in alveolar type II cells in IPF, and epithelial *Serpine1* promotes p53-p21-Rb-dependent cellular senescence; Epithelial-specific deletion of *Serpine1* attenuates bleomycin-induced alveolar type II (ATII) cell senescence and attenuates the development of pulmonary fibrosis (15). *FSTL1* also has established profibrotic functions. Genetic reduction or antibody-mediated inhibition of *FSTL1* attenuates bleomycin-induced fibrosis (16, 17), and *FSTL1* has been linked to TGF-β signaling, epithelial injury, fibroblast activation, and epithelial senescence (18).

Notably, none of the eQTL intervals for the prioritized genes overlapped with previously identified QTLs for MUC5B protein abundance or radiomic-features (10), suggesting that no single prioritized cis-regulated gene accounts for MUC5B or radiomics-associated genetic signals. Instead, multiple genetically regulated epithelial genes may collectively contribute to injury and repair responses. Together, these findings indicate that the discordance between MUC5B abundance and lung abnormality among mice with the same *Muc5b* promoter genotype is due to differences in genetically regulated epithelial responses to lung injury.

The incomplete penetrance of the *MUC5B* promoter risk variant suggests that increased *MUC5B* expression alone is insufficient to determine whether an individual develops IPF. Our findings provide a potential framework for understanding how genetic background and epithelial transcriptional responses may contribute to this variability. Despite sharing the same *Muc5b* promoter genotype, Diversity Outbred mice exhibited substantial variation in both MUC5B protein abundance and radiographic lung abnormalities following bleomycin-induced injury. Moreover, although these two phenotypes were significantly correlated, some mice exhibited discordant MUC5B abundance and lung abnormality severity, suggesting that increased MUC5B and lung injury are not uniformly coupled. The identification of genetically regulated epithelial genes and transcriptional programs associated with these phenotypes further suggests that variation in epithelial responses may contribute to differences in lung injury outcomes. Together, these findings support the possibility that genetic and transcriptional modifiers influence the relationship between MUC5B abundance and fibrotic lung abnormalities, potentially contributing to differences in disease susceptibility among individuals carrying the *MUC5B* risk allele. However, this interpretation remains a hypothesis requiring validation in human populations and functional studies.

In summary, this study characterizes the genetic regulation of lung epithelial gene expression and identifies transcriptional programs associated with interindividual variation in MUC5B protein abundance and radiographic lung abnormalities during the late stage of bleomycin-induced lung injury. Our findings suggest that genetic background and coordinated epithelial transcriptional responses may contribute to variation in MUC5B-associated lung abnormalities, even among individuals sharing the same *Muc5b* promoter genotype. Further functional studies are needed to determine whether and how the identified candidate genes contribute to MUC5B-associated epithelial remodeling and lung fibrosis.

## Methods

### Introduction of animals and datasets

The genotype, RNA-sequencing data from lung EpCAM^+^ cells, MUC5B protein assay, and radiographic assessment of interstitial lung disease included in this study were generated as part of our previously published study (10). Briefly, genetically diverse Diversity Outbred (DO) mice were challenged with bleomycin by intratracheal administration, and data were collected 10 weeks after bleomycin challenge. Detailed procedures for animal treatment, tissue collection, genotyping, RNA isolation, library preparation, sequencing, phenotyping have been described previously (10). The present study extends our previous analyses by systematically characterizing the genetic regulation of gene expression and transcriptomic variation in samples collected 10-week post-bleomycin challenge. A total of 480 mice with complete genotype, RNA-sequencing, MUC5B protein, and radiomic fibrosis phenotype data were included in the present analysis.

### Genotype data processing

Genotype data are publicly available through Zenodo (https://doi.org/10.5281/zenodo.17316693).

Genotype data were subjected to quality control at both the sample and marker levels. Samples with >10% missing genotype calls, genetically duplicate samples, and samples with discordance between genetically inferred and recorded sex were excluded. Markers with >10% missing genotypes or uninformative genotype distributions were also removed. A total of 111,473 quality-controlled genetic markers were included in the present analysis.

Genotype probabilities were calculated using the Carter-Falconer mapping function with a genotyping error probability of 0.002 and converted to founder allele probabilities under an additive allele model. Kinship matrices were calculated from founder allele probabilities using the leave-one-chromosome-out (LOCO) approach.

Principal component analysis (PCA) of allele probabilities was performed using the top 10% most variable marker-by-founder allele features across mice. Features were standardized prior to PCA. The first two principal components were visualized with mice annotated by DO generation and sex.

### RNA-sequencing data processing

RNA-sequencing data are available in the NCBI Sequence Read Archive (SRA) under accession number SRP661066. RNA-sequencing data were initially processed as described previously (10). Briefly, raw RNA-sequencing reads were quantified against the Mus musculus transcriptome using Kallisto (v0.48.0), and transcript-level abundance estimates were summarized to the gene level using tximport (v1.34.0) based on GENCODE mouse annotation (vM33). Gene-level count data were filtered to retain genes with counts ≥10 in all samples, resulting in 12,015 genes retained for downstream analyses.

### Phenotype data processing

MUC5B protein data are publicly available through Zenodo (https://doi.org/10.5281/zenodo.17316693). MUC5B protein levels were normalized using a rank-based inverse normal transformation.

Extent of interstitial lung disease was quantified using the first principal component (PC1) derived from five highly correlated micro-CT radiomic features (gray-level size-zone matrix gray-level non-uniformity normalized, gray-level co-occurrence matrix joint entropy, gray-level co-occurrence matrix joint energy, gray-level co-occurrence matrix maximum probability, and first-order entropy) which were previously shown to map to a common quantitative trait locus (QTL) and collectively capture a radiographic pattern of parenchymal consolidation (10). Prior to principal component analysis, each radiomic feature was independently normalized using a rank-based inverse normal transformation to account for differences in scale and distribution across features. This composite metric, hereafter referred to as the radiomic interstitial lung disease (ILD) score, was used as the primary measure of interstitial lung abnormalities throughout the study.

### Hierarchical clustering of mice based on phenotypes

Hierarchical clustering was performed based on Euclidean distances calculated from the MUC5B and radiomic ILD measurements, using average linkage. The resulting dendrogram was cut at a height of 1.7 to define phenotypic clusters.

### eQTL mapping

Expression quantitative trait locus (eQTL) mapping was performed using the qtl2 R package (version 0.36, https://kbroman.org/qtl2/). Gene-level RNA-sequencing counts were variance-stabilized using DESeq2 (v1.46.0) and subsequently subjected to a quantile-based inverse normal transformation across samples for each gene.

Genome-wide eQTL scans were performed using scan1, incorporating the LOCO kinship matrix to account for relatedness among DO mice and including sex and DO generation as additive covariates. X-chromosome-specific covariates were additionally included to account for sex-dependent genotype structure on the X chromosome.

eQTL peaks were identified using a LOD drop of 1.5, and associations with LOD scores > 7. To assess the statistical significance of eQTL associations, we randomly selected 56 genes and performed gene-specific permutation testing using the scan1perm() function in R/qtl2 with 1,000 permutations per gene to generate empirical null distributions of the genome-wide maximum LOD scores. These permutation-derived distributions were then used to calculate P values adjusted for genome-wide testing using the family-wise error rate (FWER), followed by false discovery rate (FDR) adjustment across multiple expression traits. This permutation-based multiple-testing procedure follows the approach described previously (19, 20). eQTLs were considered significant when the final adjusted P value <0.05. eQTLs were classified as cis when the eQTL peak was located on the same chromosome and within 1 Mb of the gene boundaries; all other associations were classified as trans.

Variants within the QTL confidence interval were queried from the Collaborative Cross variant database (GRCm39, Ensembl release 104). SNP-level association mapping was performed for this gene using scan1snps, incorporating founder haplotype probabilities, a leave-one-chromosome-out kinship matrix, and the same covariates used in the genome-wide eQTL analysis. Genes within the QTL interval were annotated using Ensembl gene annotations (GRCm39, release 104). Founder haplotype effects at the locus were estimated using scan1blup.

To characterize the genomic distribution of regulatory loci, eQTLs were aggregated across genomic windows and the numbers of cis- and trans-eQTLs within each window were calculated to identify regions of increased eQTL density.

### Trans-eQTL hotspot and functional enrichment analysis

To identify genomic regions enriched for trans-eQTLs, significant trans-eQTLs were summarized across the genome using 1-Mb sliding windows with a 0.8-Mb step size. Trans-eQTL density was defined as the number of trans-eQTLs within each window, and the window containing the highest number of trans-eQTLs was designated as the primary trans-eQTL hotspot.

### Conditional analysis of the chromosome 17 trans-eQTL hotspot

To determine whether the trans-eQTL associations clustered at the chromosome 17 hotspot reflected a shared underlying genetic signal, we performed conditional QTL mapping using the peak SNP identified from SNP-level association analysis. Founder allele probabilities at the peak SNP were derived from founder haplotype probabilities using genoprob_to_snpprob. Based on the strain distribution pattern of the peak SNP, mice were assigned a genotype-derived covariate representing the corresponding founder allele.

The eQTL scan was then repeated simultaneously for all genes mapped to the chromosome 17 trans-eQTL hotspot, with the peak-SNP genotype included as an additional covariate together with the covariates used in the original eQTL analysis. Conditional and unconditioned LOD profiles across the hotspot were compared to assess attenuation of the trans-eQTL signals after accounting for the peak variant. Substantial attenuation of associations across multiple genes was interpreted as evidence that these trans-eQTL signals were driven by a shared genetic signal at the chromosome 17 hotspot.

### Differential gene expression analysis

Differential gene expression analysis was performed using DESeq2 (v1.50.2) (21). MUC5B protein level and radiomic ILD score, represented by the first principal component (PC1) derived from five micro-CT radiomic features, were modeled as continuous variables. Separate DESeq2 models were fitted to identify gene expression changes associated with MUC5B protein levels and radiomic ILD score, and the interaction between MUC5B protein levels and radiomic ILD score, with DO generation and sex included as covariates in each model. Differentially expressed genes were identified at a Benjamini-Hochberg false discovery rate (FDR) adjusted P value < 0.05. Positive and negative log2 fold changes indicate increased and decreased gene expression, respectively, with increasing MUC5B protein levels or radiomic ILD score.

### Functional enrichment analysis

Ensembl gene identifiers were stripped of version suffixes and converted to Entrez Gene identifiers using org.Mm.eg.db (v3.22.0) (https://bioconductor.org/packages/org.Mm.eg.db/). Gene Ontology (GO) over-representation analyses were performed using the clusterProfiler (v4.18.4) R package (22). Multiple-testing correction was performed using the BH method, with P-value and q-value cutoffs of 0.05.

### Partial least squares regression

Partial least squares (PLS) regression was used to characterize multivariate gene-expression patterns associated with MUC5B protein levels and radiomic ILD score. Genes included in the analysis were restricted to those with significant eQTLs and significant associations with both MUC5B protein abundance and the radiomic ILD score (adjusted p < 0.05). Gene-expression measurements were used as predictor variables.

Separate PLS models were fitted for MUC5B protein abundanc and radiomic ILD score using the mdatools R package. Prior to PLS analysis, each phenotype was adjusted for sex and DO generation using linear regression, and the resulting residuals were used as response variables. Predictor variables were autoscaled, and 10-fold cross-validation was used to evaluate model performance and select the optimal number of latent components. Gene contributions to each phenotype were quantified using variable importance in projection (VIP) scores.

To compare transcriptional associations with MUC5B and radiomic ILD score, VIP scores from the two PLS models were matched by gene. Genes with VIP scores above the median in both models were classified as dual-associated genes, whereas genes exceeding the median in only one model were classified as MUC5B- or radiomic ILD score-specific. For dual-associated genes, a joint-VIP score was calculated as the Euclidean magnitude of the two VIP scores, and used to prioritize genes showing strong associations with both phenotypes.

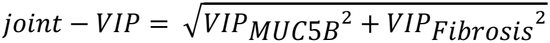

### Weighted gene co-expression network analysis

Weighted gene co-expression network analysis (WGCNA) was performed using variance-stabilized RNA-seq expression data. Genes with fewer than 10 reads in at least 80% of samples were excluded, and count data were transformed using the variance-stabilizing transformation implemented in DESeq2. Expression data were adjusted for sex and generation using an empirical Bayes linear model prior to network construction.

A signed weighted co-expression network was constructed using the WGCNA package with a soft-thresholding power of 4. Modules were identified using hierarchical clustering with dynamic tree cutting (deepSplit = 2, minimum module size = 30) and merged at a cut height of 0.25. Module eigengenes were calculated as the first principal component of expression within each module, and associations with MUC5B protein levels and the radiomic ILD score phenotype were evaluated using Pearson correlations. Corresponding P values were calculated using the Student asymptotic method and adjusted for multiple testing using Bonferroni correction.

For gene-level characterization, module membership (MM) was calculated as the correlation between individual gene expression and the corresponding module eigengene, and gene significance (GS) was calculated as the correlation between gene expression and each phenotype. For visualization of the cyan module, intramodular connectivity was calculated using softConnectivity, and the top 10% of genes ranked by intramodular connectivity were retained for network visualization. Pairwise connections were quantified using topological overlap (TOM), and only connections with TOM weight > 0.1 were displayed.

